# An Integrated Computational and Experimental Pipeline for Developing Porosome-Targeted Small Molecules and Engineered Peptide-Based Therapeutics for Alzheimers Disease

**DOI:** 10.64898/2026.12.05.771599

**Authors:** Simran Bhatia, Sushmita R. Patil, Won Jin Cho, Bhanu P. Jena

## Abstract

A central challenge in overcoming diseases resulting from defects in the cellular nanoscale multiprotein porosome secretory complexes, is the consequent alteration of other proteins within the complex. By exploiting our understanding of the molecular interactions between proteins within the complex, Porosome Therapeutics, Inc., has developed clinically relevant integrated computational and experimental approaches to engineer peptides and identify small molecules to treat diseases. Here we report the identification of small molecules and peptides for the treatment of Alzheimers disease (AD), that effectively dissociate beta amyloid Aβ_1-42_ complexes and significantly reduce levels of the FDA biomarker pTau217 release from human AD neurons. Results from this study lays the foundation for the use of structural biology and AI in porosome-targeted, accelerated design and development of precision, safe and effective medicines.

## INTRODUCTION

Alzheimer’s disease (AD) is characterized by progressive neurodegeneration and cognitive decline, driven by disruptions in neuronal metabolism and secretion^1–5^. A central challenge in Alzheimer’s disease is understanding the mechanism of neuronal secretory dysfunction. In an earlier study^5^, analysis of postmortem hippocampal human brain tissue and AD neuronal cultures demonstrate that there is a marked depletion of proteins in the porosome secretory portal^4–9^, among them SNAP-25, Syntaxin-1A, and ATP1A3, establishing a mechanistic link between Aβ toxicity and synaptic failure. Exploiting AI, we revealed how beta-amyloid disrupts key protein interactions within the neuronal porosome secretory machinery^5–9^. Here we further define at the molecular level, the protein interactions within the neuronal porosome complex and binding of the Aβ_1-42_ that disrupts these interactions. Results from these structural studies provide a window for the identification of small molecules and engineered peptides that were able to dissociate Aβ_1-42_ complexes, abrogate interaction between Aβ_1-42_ and porosome proteins and reduce the release of the FDA biomarker pTau217 from human AD neurons.

Furthermore, the porosome secretory nanomachine is present at the cell plasma membrane, and over 70% of drugs target membrane proteins. However, the atomic structure of less than 2% of membrane proteins are known, limiting AI capability to adequately train and effectively use AI in advancing drug design and development. Results from the current study, and ongoing cryo-EM studies provide new ‘ground truths’ on porosome membrane protein structure and dynamics, that will help train AI agents for accelerated drug design and development.

## MATERIALS AND METHODS

### Molecular Docking, Binding Energy Calculation and Dissociation Constants Predictions

The interaction between proteins within the porosome complex and with the engineered peptides and Aβ_1-42_ was computationally studied using molecular docking. Molecular docking studies were performed using Haddock 2.4 web server tool^10^ and Gibbs free energy (ΔG) interactions calculated using Prodigy^11^ at 37°C.

### Preparation of Aβ_1-42_ and Engineered Peptides

The Aβ_1-42_ was purchased from Thermoscientific (J66387). 1 mg of Aβ_1-42_ (mol wt. 4514.10 g/mol) was solubilized using 1,1,1,3,3,3-hexafluoro-2-propanol (HFIP) (222 µL). The mixture was vortexed and 10 µL of solution was aliquoted into different vials. The HFIP was allowed to evaporate at room temperature, and the Aβ_1-42_ sample was finally dried using speedvac. The dried Aβ_1-42_ vials were stored at −20 °C for further use. The final amount of Aβ_1-42_ in each vial was 0.045 mg. The peptides [**Table I**] were designed computationally and synthesized by a US vendor. 100 µM stock of the lyophilized powder form of the peptides were prepared by dissolving in MilliQ water prior to use.

**Table I:** Engineered decoy peptides and their molecular weights are shown.

| **Peptides** | **Molecular weight (mg)** |
|---|---|
| PAI-AD-400a | 720.87 |
| PAI-AD-400b | 775.91 |
| PAI-AD-400c | 733.87 |
| PAI-AD-400d | 767.93 |
| PAI-AD-400e | 717.87 |
| PAI-AD-400f | 669.83 |
| PAI-AD-400g | 728.70 |
| PAI-AD-400h | 689.86 |
| PAI-AD-400i | 739.92 |
| PAI-AD-400j | 678.84 |
| PAI-AD-400C | 652.84 |

### Dynamic Light scattering (DLS)

DLS was employed to determine the size (d.nm) of Aβ_1-42_ alone and in the presence and absence of the small molecules or engineered peptides. Samples of Aβ_1-42_ (10 µM) were prepared with and without each of the engineered peptides (10 µM). Specifically, Aβ_1-42_ samples were prepared by dissolving the 0.045 mg of Aβ_1-42_ in 20 mM NaOH, bringing the final volume of the solution to 100 µL. The samples were vortexed and the final concentration of Aβ_1-42_ in the stock solution was 100 µM. The control samples without the peptide were prepared by incubating 10 µL (10 µM) of the Aβ_1-42_ in phosphate buffer saline (PBS) (pH 7.2, 50 mM), bringing the final volume of the sample to 100 µL. The samples with peptides were prepared by incubating 10 µM Aβ_1-42_ with 10 µM peptide in phosphate buffer saline (pH 7.2, 50 mM). All samples were incubated at 37 °C for 24 h. Particle size (d.nm) were measured and recorded using a Nano-ZS90 zetasizer (Malvern Panalytical instruments Ltd.) having He-Ne laser beam. The samples were allowed to equilibrate for 45 s in the zetasizer prior to analysis at 25 °C. Concentration studies using engineered peptides were performed by incubating the 10 µM of Aβ_1-42_ with 5, 10 and 20 µM of peptide for 24 h at 37 °C. Time course studies were performed by using 10 µM of Aβ_1-42_ incubated with 10 µM of each peptide for different period (2 h, 4 h, 6 h and 24 h) at 37 °C. Experiments were performed in triplicates and the data was recorded and analyzed using Malvern zetasizer software. To quantitatively characterize the biphasic behavior of each peptide, the half-maximal inhibitory concentration (IC50) for disaggregation and half-maximal effective concentration (EC50) for re-aggregation were estimated by linear interpolation of normalized hydrodynamic size data using Eq. 1.

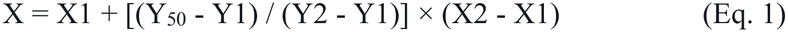

### Human Brain Organoid Culture and Treatment

Human brain organoids (CIPO-BWL001K-20 Organoid) were purchased from Acro Biosystems (Newark, DE, 19711). Organoids were seeded in a 96-well Ultra-Low Attachment Plate with one organoid in each well containing 200 µL of cerebral organoid maintenance and differentiation medium. After 30 days, the experimental organoids were cultured with Aβ_1-42_ (10 µM,) to induce Alzheimer’s disease conditions. A minimum of seven days after incubation with Aβ_1-42_, organoids were either treated once with vehicle (AD) or with the engineered decoy peptide. The experimental organoids were continually exposed to 10 µM Aβ_1-42_. Organoid size was monitored every 24h. Organoids were maintained at 37 °C and 5% CO_2_.

### Human Neuronal Cell Culture

SH-SY5Y cells were seeded into 12-well plates at an 80% confluence in 1.0 ml culture medium (DMEM/F12 supplemented with 10% FBS) and allowed to adhere overnight, followed by differentiation induced via a 5-day incubation in differentiation medium (1% FBS, 10μM Ratinoic acid). The differentiated cells were subsequently treated with 10μM of beta-amyloid (A*β*_1-42_) in the presence or absence of 10μM of the specific decoy peptide, and the culture medium was harvested after 48 hours for ELISA analysis. 200 μL of the culture medium was used for each ELISA measurement.

### Elisa Measurements of pTau217

Human Tau (phospho-T217) ELISA Kit was purchased from Abcam (Cambridge, UK, Cat. No. AB318936) and the manufacturer’s instructions were followed. The optical density (OD) at 450 nm was determined with a BioTek Synergy HT microplate reader (BioTek, Winooski, VT, USA).

### Statistical Analysis

All experiments were performed in triplicate (n=3) and data are expressed as mean ± standard deviation (SD). The statistical significance for inhibitory effect of PAI-100a on Aβ_1-42_ aggregation was determined by one-way ANOVA with Dunnett’s multiple comparison test. *** p<0.001 ****p<0.0001. Analysis of the effect of different engineered peptides on Aβ_1-42_ aggregation, the statistical analysis was performed using one-way ANOVA with Brown-Forsythe and Welch correction, followed by Dunnett’s multiple comparison test for comparing each peptide to Aβ_1-42_ control. The statistical analysis for studying the effect of concentrations of different engineered peptides and time-course studies used two-way ANOVA with Dunnett’s multiple comparison test. Data is expressed as mean ± SD, n=3. Statistical significance was set at p < 0.05. All statistical analyses were performed using GraphPad Prism v 10.

## RESULTS

### Molecular interactions between porosome proteins and Aβ_1–42_ on such interactions

The interaction between porosome associated proteins ATP1A3 and ATP2B1 are highlighted in **Figure 1a** and the inhibition of this protein-protein interaction by Aβ_1–42_ is shown in **Figure 1b**. The binding energy for the interaction between ATP1A3 and ATP2B1 was observed to be −8.5 kcal mol⁻¹ and the dissociation constant was 9.5 × 10⁻^7^ M. However, on binding of Aβ_1–42_ to one of the porosome protein, the binding energy between ATP1A3 and ATP2B1 increased to −7.6 kcal mol⁻¹ and the dissociation constant increased to 4.5 × 10⁻^6^ M, reflecting possible alteration of the porosome complex and its function.

**Figure 1:**
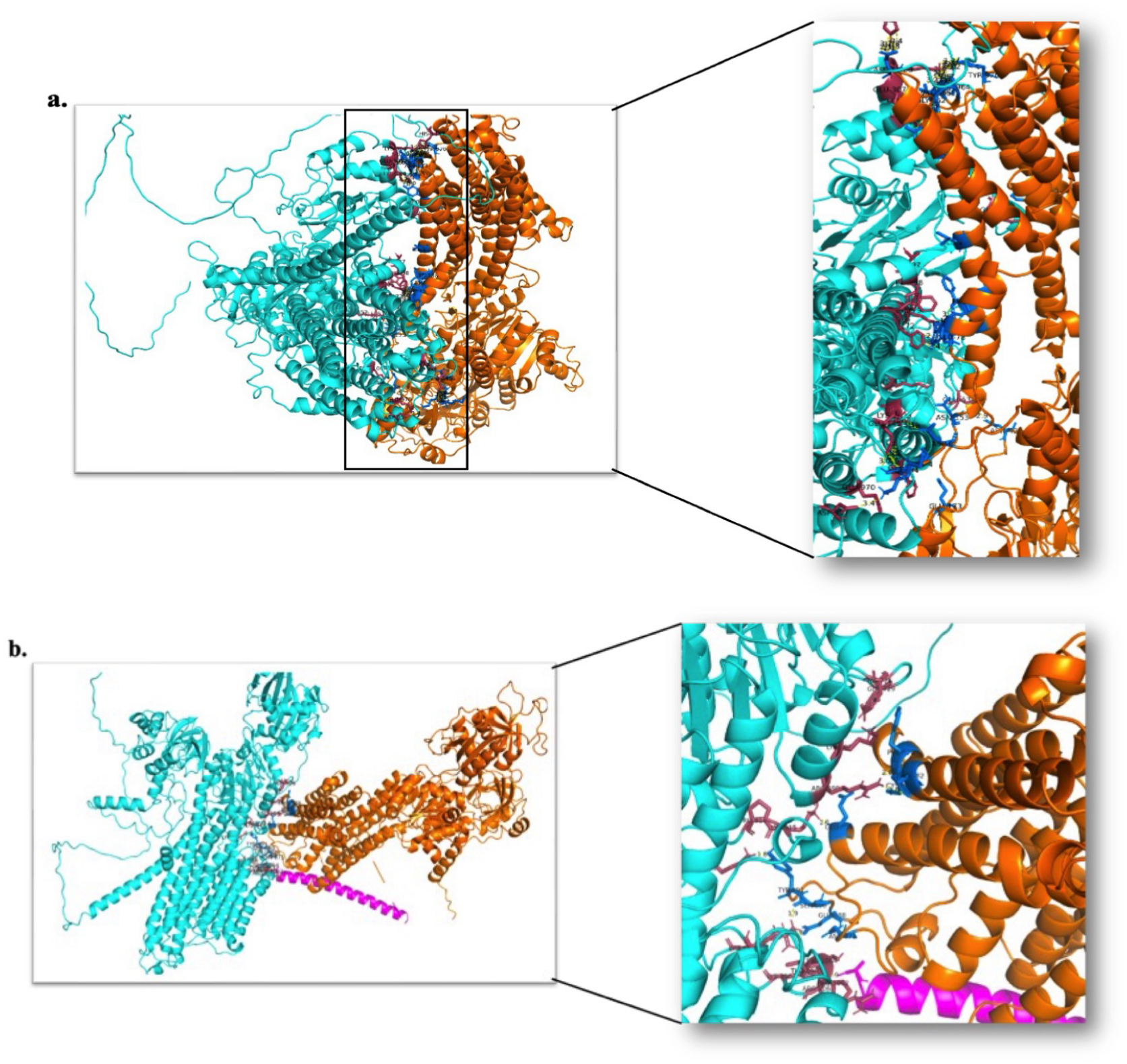
Molecular docking studies reveal stable and multi-point interactions between porosome proteins ATP1A3 (orange), ATP2B1 (cyan) and the beta amyloid peptide Aβ_1-42_. The docking was performed using HADDOCK 2.4 web server tool and the docked complexes were analyzed using PyMol. (**a**) Molecular docking study highlighting interaction between porosome protein ATP1A3 (orange) and ATP2B1 (cyan). (**b**) Note how binding of Aβ_1-42_ alters the interactions between the two porosome proteins ATP1A3 and ATP2B1.

### Binding interaction of the identified small molecules (PAI-AD-100a, PAI-AD-100b, PAI-AD-100c) with porosome proteins ATP1A3 and ATP2B1

The structure and changes to the molecular interactions between porosome proteins ATP1A3 and ATP2B1 following Aβ_1–42_ binding, and results from earlier studies available in the data base, help identify the three small molecules that could inhibit the interaction of porosome proteins with Aβ_1–42_. We then investigated the molecular mechanism of interaction of the three small molecules (PAI-AD-100a, PAI-AD-100b and PAI-AD-100c) with the two porosome proteins ATP1A3 and ATP2B1 that bind to and are negatively impacted by Aβ_1–42_ and previously implicated in the secretory dysfunction associated with Alzheimer’s disease^4,5^. As shown in **Figure 2**, it was observed that all the three small molecules were able to interact with ATP1A3 and ATP2B1 at different locations as highlighted in **Table II**. Among the three small molecules, PAI-AD-100a displayed the highest binding affinity toward both target proteins, with binding free energies of −7.0 kcal mol⁻¹ for ATP2B1 and −7.65 kcal mol⁻¹ for ATP1A3, corresponding to predicted dissociation constants of 8 × 10⁻^6^ M and 2.5 × 10⁻^6^ M, respectively. In comparison, PAI-AD-100b exhibited moderate binding (−6.5 and −6.79 kcal mol⁻¹ toward ATP2B1 and ATP1A3, respectively), while PAI-AD-100c showed the weakest interactions with both proteins (−5.9 kcal mol⁻¹; Kd ≈ 46–47 × 10⁻⁶ M). Notably, PAI-AD-100a demonstrated stronger binding toward ATP1A3 than ATP2B1, suggesting a higher affinity for ATP1A3. These findings identify PAI-AD-100a as the most promising candidate among the three molecules and justified further investigation as a potential inhibitor of the ATP1A3–Aβ1–42 interaction to mitigate amyloid-induced secretory dysfunction related to Alzheimer’s disease.

**Figure 2:**
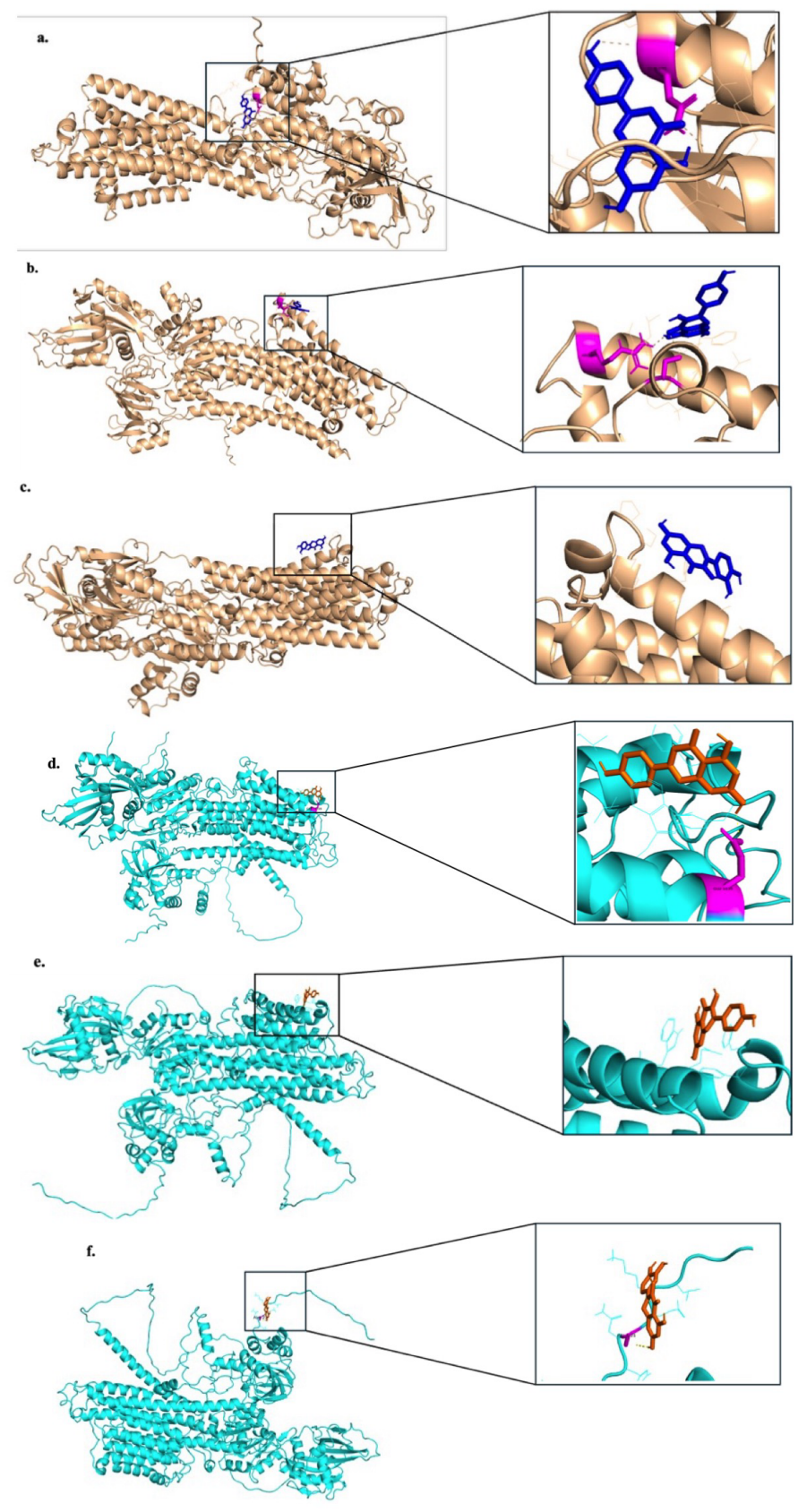
Docking studies reveal stable molecular interactions between porosome proteins ATP1A3 and ATP2B1 with the three small molecules identified using AI approaches. Docking was performed using HADDOCK 2.4 web server tool and the docked complexes were analyzed using PyMol. Molecular docking studies shows the interactions between ATP1A3 (brown) and the small molecules (**a**) PAI-AD-100a (blue), (**b**) PAI-AD-100b (blue) and (**c**) PAI-AD-100c (blue). Similarly, molecular docking studies reveal the interactions between ATP2B1 (cyan) and the three small molecules (**d**) PAI-AD-100a (orange), (**e**) PAI-AD-100b (orange) and (**f**) PAI-AD-100c (orange). The interacting residues are highlighted in magenta.

**Table II:** Molecular parameters expressed in binding energies and dissociation constants of interactions between porosome proteins ATP1A3, ATP2B1 and the identified small molecules.

|  | **ATP2B1** |  |  | **ATP1A3** |  |  |
|  | *PAI-AD-100a* | *PAI-AD-100b* | *PAI-AD-100c* | *PAI-AD-100a* | *PAI-AD-100b* | *PAI-AD-100c* |
|---|---|---|---|---|---|---|
| Interacting residues | Major-Glu1039,<br>Minor interaction-Phe 954 | Only weaker interaction with LEU 956 | Only weaker interaction with Asn22. No strong bonds | GLN 695, Lys 716 | Arg 999, Ser 932, Ile 993 | Ala952, Ala 955 |
| ΔG (kCal mol<sup>-1</sup>) | -7 | -6.5 | -5.9 | -7.65 | -6.79 | -5.9 |
| Dissociation constant (Kd) (M) | 8×10<sup>-6</sup> | 16×10<sup>-6</sup> | 46×10<sup>-6</sup> | 2.5×10<sup>-6</sup> | 10.6×10<sup>-6</sup> | 47×10<sup>-6</sup> |

### Demonstration of binding inhibition between ATP1A3 and Aβ_1–42_ by PAI-AD-100a

The molecule PAI-AD-100a was found to be promising as compared to other two small molecules. Therefore, the inhibitory effects of PAI-AD-100a were investigated for ATP1A3 and Aβ_1–42_. The inhibitor effects were initially investigated using molecular docking and then were confirmed experimentally.

### Binding inhibition between ATP1A3 and Aβ_1–42_ by PAI-AD-100a

To understand the effect of PAI-AD-100a on binding between Aβ_1–42_ and ATP1A3, the ATP1A3-PAI-AD-100a complex was used as receptor and Aβ_1–42_ was docked as the ligand to the complex. Results from this study shows that the binding of PAI-AD-100a to ATP1A3, abrogates Aβ (1-42) interaction with the ATP1A3 protein (**Figure 3a**). The docking studies demonstrate the loss of both polar and non-polar interactions between Aβ_1–42_ and the PAI-AD-100a-ATP1A3 complex.

**Figure 3:**
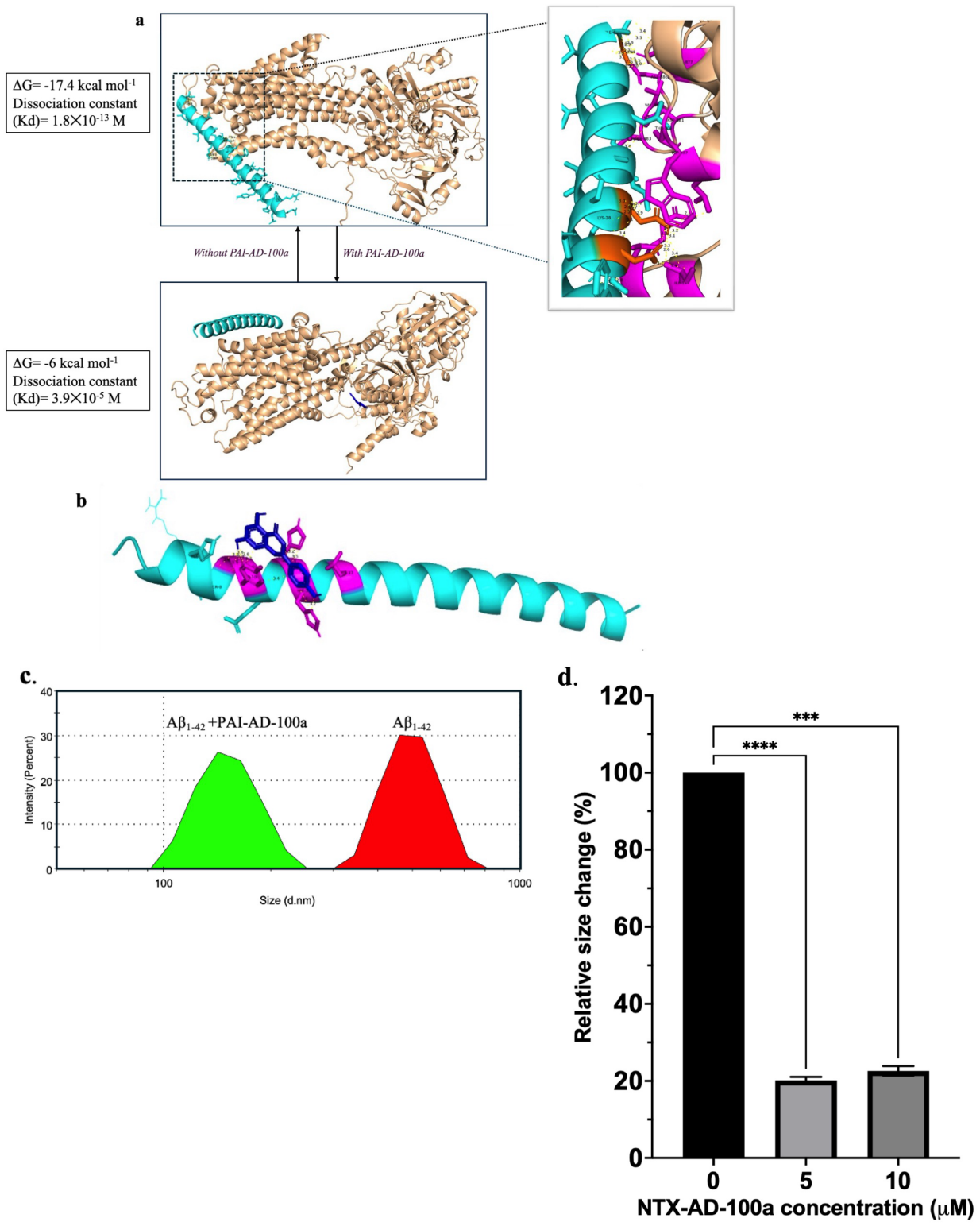
PAI-AD-100a binds to Aβ_1-42_, inhibiting its binding to the porosome protein ATP1A3 and promoting the disassembly of Aβ_1-42_ complex. Molecular mechanism of the inhibition of binding interactions between Aβ_1-42_ and ATP1A3 by PAI-AD-100a. (**a**) Molecular docking highlighting the interaction of Aβ_1-42_ (cyan) with ATP1A3 (brown) in the presence and absence of PAI-AD-100a (blue). The figure shows the residues Asn 27, Lys 28 and Ile 41 of Aβ_1-42_ interacting with ATP1A3 without PAI-AD-100a whereas the docking shows no interaction between Aβ_1-42_ and ATP1A3 in the presence of PAI-AD-100a. (**b**) Binding of PAI-AD-100a (blue) to Aβ_1-42_ (cyan). (**c**) A representative Zetasizer experiment demonstrating significant reduction in size of Aβ_1-42_ oligomer upon binding with PAI-AD-100a. (**d**) Dose effect of PAI-AD-100a on Aβ_1-42_ oligomer disaggregation. All experiments were performed in triplicates with error bars representing standard deviation. Statistical significance was determined by one-way ANOVA with Dunnett’s multiple comparison test. *** p<0.001 ****p<0.0001. Incubation conditions: Aβ_1-42_-10 µM; PAI-AD-100a-0, 5 and 10 µM; Phosphate Buffered Saline (PBS) pH 7.2.

Furthermore, the binding energy calculations presented in **Table III** show a significant reduction in the binding affinity of Aβ_1–42_ toward the ATP1A3-PAI-AD-100a complex compared to its binding with just the ATP1A3 protein. In the absence of PAI-AD-100a, ATP1A3 exhibited a strong binding affinity toward Aβ_1–42_, with a binding free energy (ΔG) of −17.4 kcal mol⁻¹ and a predicted dissociation constant (Kd) of 1.8 × 10⁻¹³ M, indicating the formation of a highly stable complex. However, pre-binding of PAI-AD-100a to ATP1A3 substantially reduced the interaction with Aβ_1–42_, as evidenced by a less favorable binding free energy of −6.0 kcal mol⁻¹ and a markedly increased Kd of 3.9 × 10⁻⁵ M. This corresponds to an approximately 2.2 × 10⁸-fold reduction in binding affinity, suggesting that PAI-AD-100a effectively disrupts the ATP1A3–Aβ_1–42_ interaction. The reduced affinity may result from steric interference, competition for overlapping binding residues, or peptide-induced conformational changes that impair Aβ_1–42_ recognition by ATP1A3.

**Table III:** Molecular parameters highlighting binding energies and dissociation constants for interactions between Aβ_1-42_, porosomal protein and PAI-AD-100a.

|  | ATP1A3-Aβ<sub>1-42</sub> |  | Aβ<sub>1-42_</sub> PAI-AD-100a |
|  | **With PAI-AD-100a** | **Without PAI-AD-100a** |  |
|---|---|---|---|
| Type of interaction | No interaction between **PAI-AD-100a** bound ATP1A3 with Aβ<sub>1-42</sub> | Stronger interaction | Gly 9 |
| ΔG (kcal mol<sup>-1</sup>) | -6 | -17.4 | -6.28 |
| Dissociation constant (Kd) (M) | 3.9×10<sup>-5</sup> | 1.8×10<sup>-13</sup> | 24×10<sup>-6</sup> |

To further examine the inhibitory mechanism, the direct interaction between PAI-AD-100a and Aβ_1–42_ was evaluated. PAI-AD-100a exhibited moderate binding toward Aβ_1–42_ with a predicted ΔG of −6.28 kcal mol⁻¹ and a Kd of 2.4 × 10⁻⁵ M, involving Gly9 of Aβ1-42. Although this interaction is considerably weaker than the native ATP1A3–Aβ_1–42_ complex, it suggests that PAI-AD-100a can directly associate with Aβ_1–42_ while simultaneously preventing its high-affinity interaction with ATP1A3. Collectively, these findings demonstrate that PAI-AD-100a effectively disrupts ATP1A3-mediated Aβ_1–42_ binding and supports its potential use as a peptide inhibitor for mitigating amyloid-associated neurotoxicity. This disruption highlights a potential mechanism by which PAI-AD-100a may interfere with amyloid association with porosome proteins, offering a mechanistic insight into its possible role in attenuating amyloid-mediated dysfunction relevant to Alzheimer’s disease pathology.

### Experimental confirmation of AI-based molecular interactions between Aβ_1-42_ and PAI-AD-100a using photon correlation spectroscopy (PCS)

The inhibitory effect of PAI-AD-100a on amyloid aggregation was further investigated by dynamic light scattering (DLS) studies (**Figures 3c and 3d**). For this, the Aβ_1–42_ complex was incubated with and without PAI-AD-100a for 24 h and size of the complex was recorded using DLS. The results show nearly 80% reduction in size of the amyloid sample incubated with PAI-AD-100a when compared to the control (**Figure 3d**). The reduction in size of the Aβ_1–42_ complex in presence of PAI-AD-100a can be clearly seen in the DLS spectrum as show in **Figure 3c**.

These observations demonstrate the inhibitory effect of PAI-AD-100a on the aggregation of Aβ_1–42_ and similar observation were made using docking studies as shown in **Figure 3b**.

### AI-guided rational designing of engineered decoy peptides for inhibiting amyloid Aβ_1-42_ interactions

The identification of PAI-AD-100a as a promising candidate for inhibition of the ATP1A3-Aβ_1–42_ interaction provided the basis for the rational design of peptide inhibitors. Building upon this success, we employed an artificial intelligence (AI)-guided rational design strategy to develop decoy peptides with enhanced affinity and specificity toward Aβ_1–42_. Critically, the peptides were designed to bind Aβ_1–42_ rather than the ATP1A3 interacting domain. Sequestering the ligand rather than occluding the receptor site leaves the native ion-transport function of ATP1A3 intact and avoids interference with the other protein–protein interactions that ATP1A3 participates within the porosome complex - a requirement for any agent intended to preserve, rather than further perturb porosome structure-function. The design process integrated structural information obtained from docking studies to generate peptide variants capable of competitively binding Aβ_1–42_ and preventing its interaction with porosome-associated proteins.

### Changes to Gibbs free energy on Aβ_1-42_-engineered decoy peptide interactions

Molecular docking analysis was performed to evaluate the binding affinity of ten engineered decoy peptides with the Aβ_1-42_ target. The binding energies (ΔG) are summarized in the **Table IV**. Interestingly, all ten decoy peptides demonstrated negative binding free energies (ΔG), indicating that all peptides interact spontaneously and favorably with the Aβ_1-42_ target under the docking conditions evaluated. The negative ΔG values confirm that peptide–amyloid complex formation is thermodynamically favorable suggesting that the designed decoy peptides possess inherent structural complementarity with the binding site of the amyloid protein. Computationally, PAI-AD-400c emerged as the most promising candidate, exhibiting the lowest binding free energy of −3.6 kCal mol^-1^ and PAI-AD-400h ranked as the second-best candidate with a ΔG of −3.5 kCal mol^-1^. This was followed by PAI-AD-400a with ΔG of −3.1 kCal mol^-1^. Computationally, the weakest complexes were formed by peptides PAI-AD-400b and PAI-AD-400d. The docking results are highlighted in the **Figure 4**.

**Figure 4:**
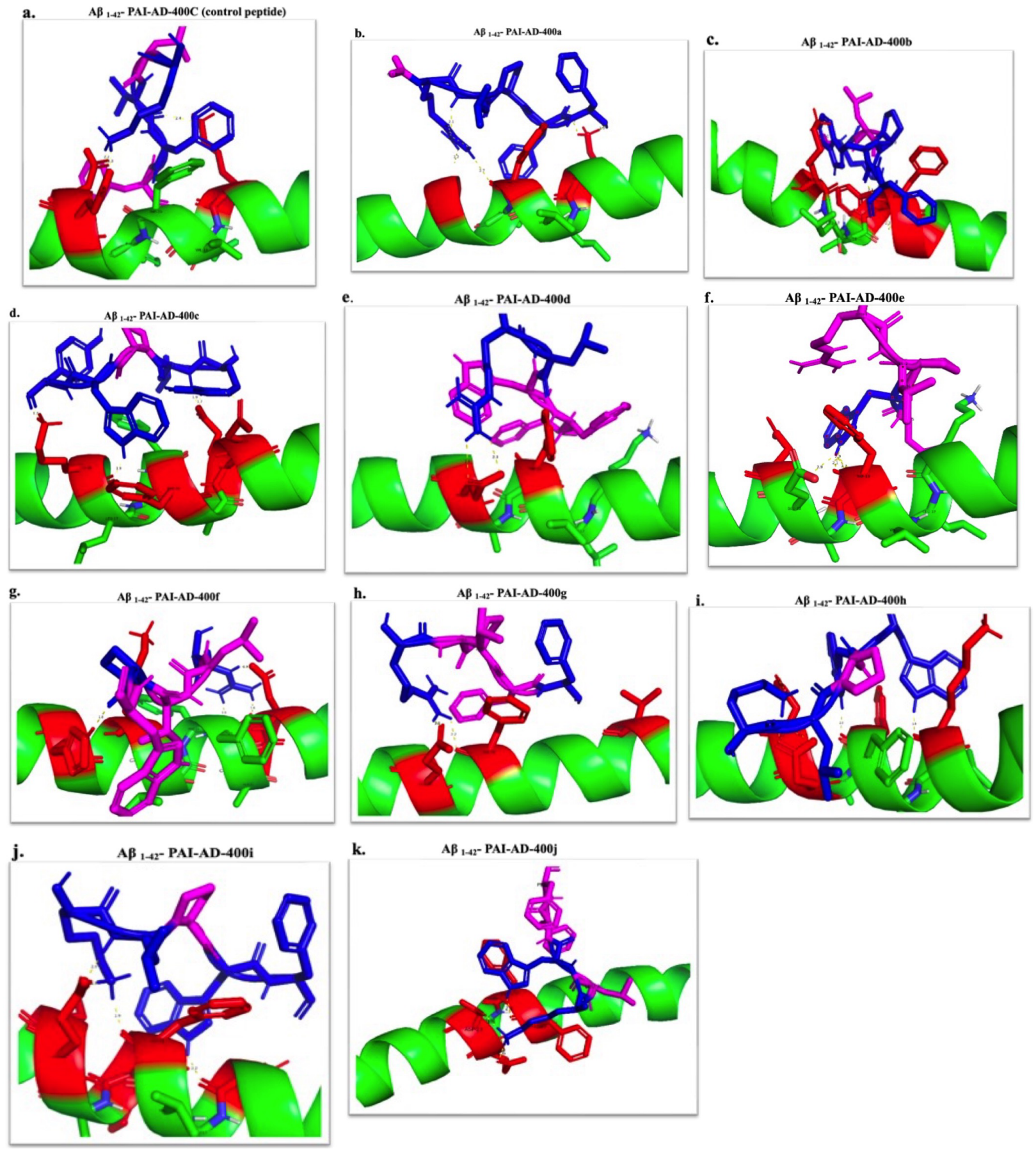
Molecular docking studies showing the stable binding of Aβ_1-42_ (green) to the engineered decoy peptides (magenta). The interacting residues of the Aβ_1-42_ are shown in red and the interacting residues of the peptides are highlighted in blue. The polar contacts between the interacting residues are depicted using yellow dotted lines. The figure highlights the polar contacts formed between the interacting residues of both Aβ_1-42_ and the peptides. The docking was performed using Haddock 2.4 docking server.

**Table IV:**
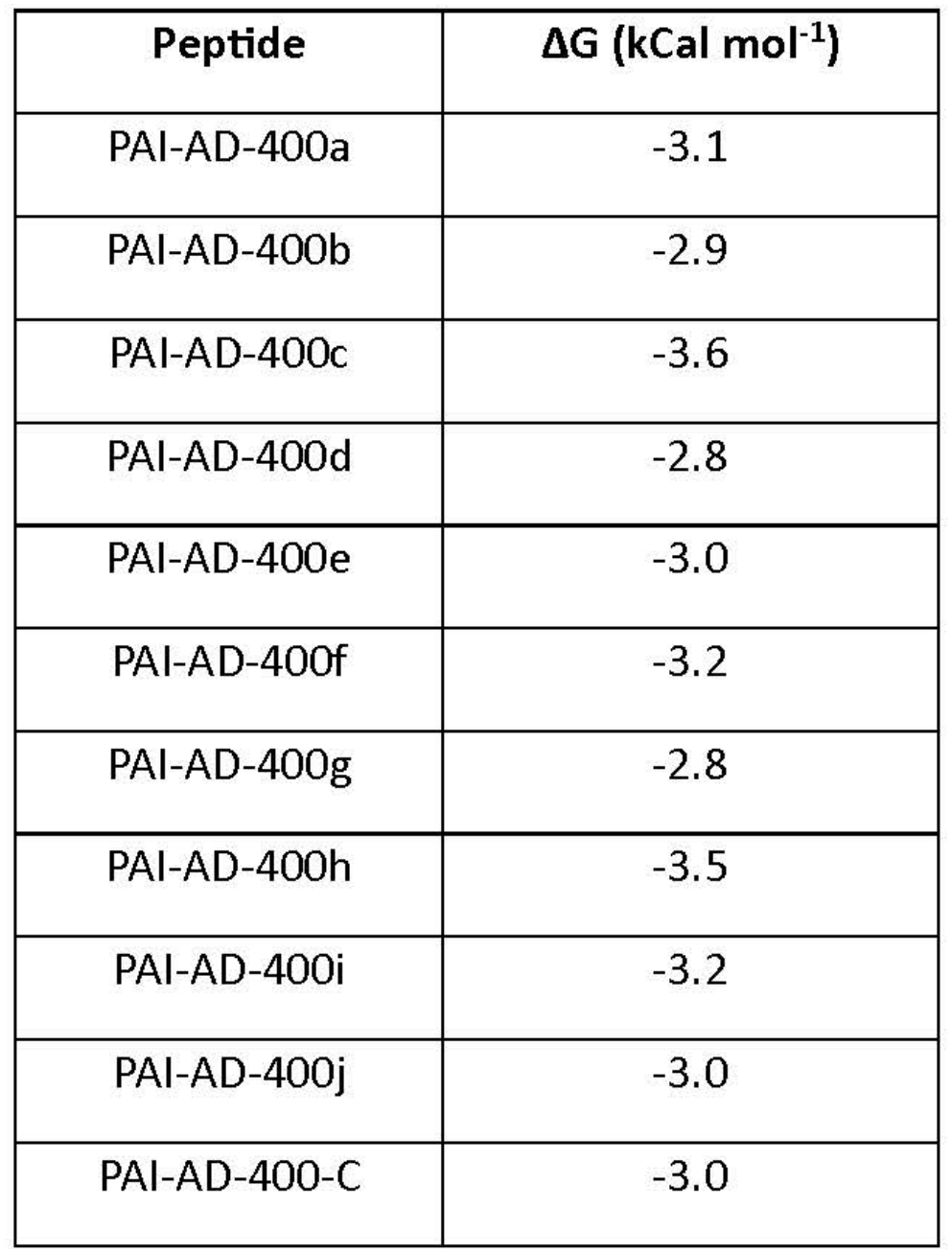
Binding energies (LlG) for the interactions between Aβ_l-42_ and decoy peptides.

| **Peptide** | **ΔG (kCal mol<sup>-1</sup>)** |
|---|---|
| PAI-AD-400a | -3.1 |
| PAI-AD-400b | -2.9 |
| PAI-AD-400c | -3.6 |
| PAI-AD-400d | -2.8 |
| PAI-AD-400e | -3.0 |
| PAI-AD-400f | -3.2 |
| PAI-AD-400g | -2.8 |
| PAI-AD-400h | -3.5 |
| PAI-AD-400i | -3.2 |
| PAI-AD-400j | -3.0 |
| PAI-AD-400-C | -3.0 |

### Disassembly of Aβ_1-42_ aggregates using decoy peptides: Screening of decoy peptides using DLS

DLS measures the hydrodynamic size distribution of particles in solution and provides a direct measurement of aggregate size as a function of time and treatment condition. To identify the most potent peptide inhibitor among the ten peptide candidates, the relative size change of Aβ_1-42_ aggregates was analyzed in the presence of each peptide and compared with the Aβ_1-42_ complex alone as control (represented as 100%). The results shown in **Figure 5a**, indicate significant variability in the Aβ_1-42_ complex dissolution capabilities of the peptides, highlighting the critical influence of peptide sequence composition, N-terminal modifications, and hydrophobic residue arrangement. PAI-AD-400a demonstrated the most pronounced Aβ_1-42_ complex dissolution capabilities among all tested peptides, reducing the relative aggregate size to approximately 33% of the control representing approximately 67% reduction in the size of Aβ_1-42_ complexes. This exceptional efficacy is likely attributable to the synergistic effect of N-terminal acetylation which neutralizes the positive charge and enhances hydrophobic contact with the Aβ_1-42_ fibril surface and the presence of a proline residue that disrupts β-sheet propagation. The decrease in the Aβ_1-42_ size after binding with peptide PAI-AD-400a is shown in **Figure 5b**. Additionally, PAI-AD-400a showed 66% reduction in the aggregate size (reduced size 33%) as compared to control peptide PAI-AD-400C which showed only 45% reduction (reduced size 55%). PAI-AD-400d was the second-best (∼51%) followed closely by PAI-AD-400h (∼51%), PAI-AD-400c (∼45%). All the active peptides share structural features including aromatic and/or bulky hydrophobic residues (Trp, Phe, Tyr) that likely facilitate hydrophobic and π–π stacking interactions at the aggregation interface of Aβ_1-42_. Structurally, it could be concluded that the combination of Lys at the N-terminus with this specific hydrophobic arrangement may not optimally engage the Aβ_1-42_ aggregation interface. The list of contributing amino acids of Aβ_1-42_ and decoy peptides is provided in **Table V**. Compared to Aβ_1-42_ control, all peptides showed statistically significant reduction in aggregation (p < 0.0001). One-way ANOVA revealed significant differences among all groups (F = 121.0, p < 0.0001). PAI-AD-400a show the strongest Aβ_1-42_ complex dissociation (33.43 ± 2.92%), while PAI-AD-400j displayed increased aggregation (122.6 ± 2.90%) compared to control.

**Figure 5:**
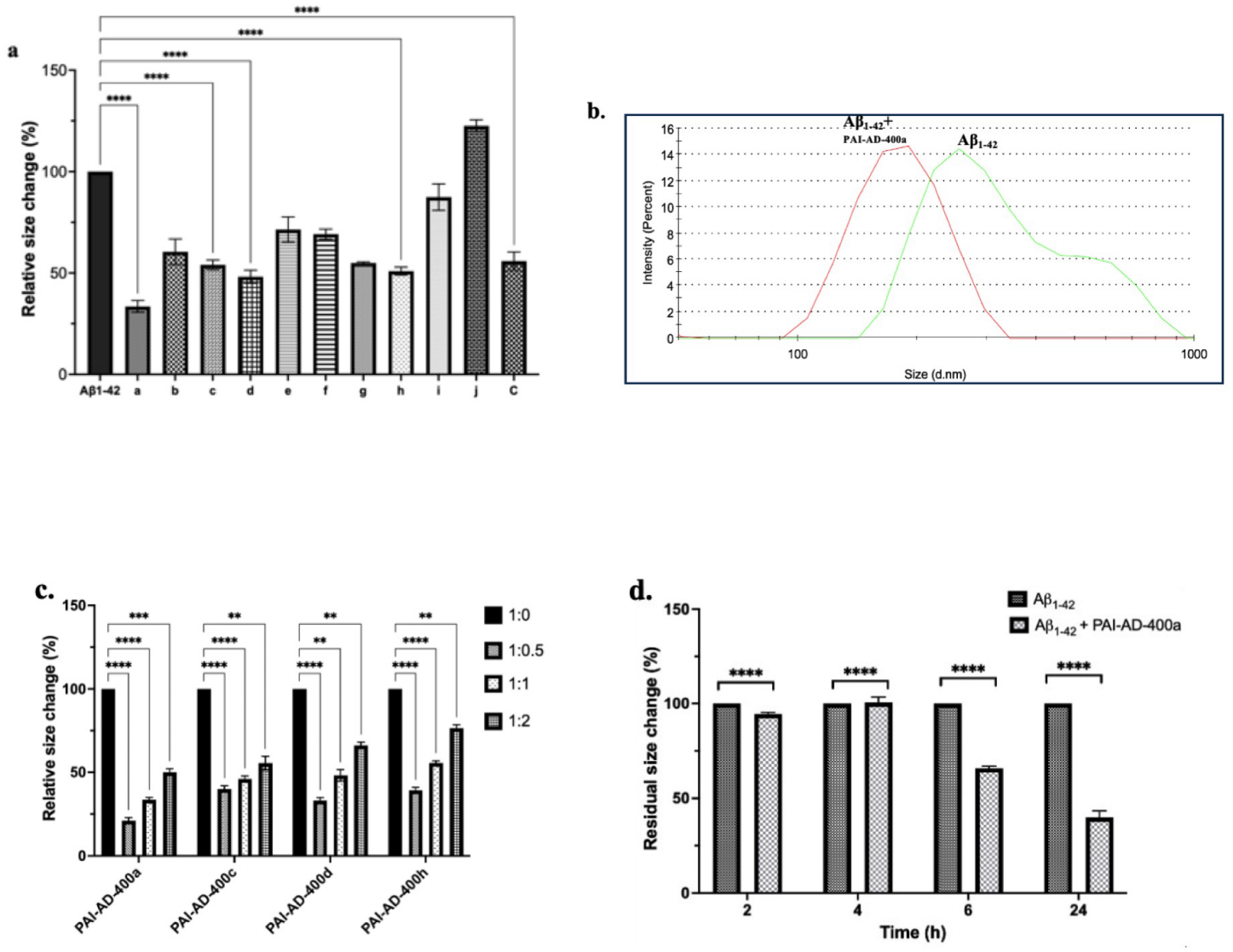
(a) Engineered decoy peptides disassemble Aβ_1-42_ aggregates. The size of aggregated Aβ_1-42_ without the peptide was used as control. (**a**) The reduction in size of Aβ_1-42_ aggregates by different peptides was calculated relative to the Aβ_1-42_ without the peptide. Incubation conditions: Aβ_1-42_-10 µM, Peptide - 10 µM, Buffer-Phosphate buffer saline (PBS, 7.2), Temperature-37 °C, Time-24 h. Data is represented as mean ± SD, n=3. Statistical significance determined by one-way ANOVA with Dunnett’s multiple comparison test. ****p<0.0001 vs Aβ_1-42_ control. (**b**) Zeta sizer showing Aβ_1-42_ without decoy peptide (green) and Aβ_1-42_ + PAI-AD-400a (red). (**c**) Effect of different peptide (PAI-AD-400a, PAI-AD-400c, PAI-AD-400d, PAI-AD-400h) concentrations on the Aβ_1-42_ aggregates. The size of aggregated Aβ_1-42_ without the peptide served as control. The reduction in size of Aβ_1-42_ aggregates by peptides was calculated relative to the Aβ_1-42_ without the peptide. All experiments were performed in triplicates with error bars representing standard deviation. Statistical significance determined by two-way ANOVA with Dunnett’s multiple comparison test. ** represents p<0.01 *** p<0.001 ****p<0.0001 vs Aβ_1-42_ control. (**d**) Effect of Peptide PAI-AD-400a on the change in size of aggregated Aβ_1-42_ over the course of 24 h. The size of aggregated Aβ_1-42_ without the peptide was kept as control at each time. The reduction in size of Aβ_1-42_ aggregates by PAI-AD-400a peptide was calculated relative to the Aβ_1-42_ without the peptide. (Incubation conditions: Aβ_1-42_-10 µM, Peptide (PAI-AD-400a)-10 µM, Buffer-Phosphate buffer saline (PBS, 7.2), Temperature-37 °C). Two-way ANOVA with Dunnett’s multiple comparison test was used to compare treated vs control at each time point. Data is expressed as mean ± SD, n=3. **** represents p<0.0001 vs Aβ_1-42_ control for each time point.

**Table V:** Table highlighting the list of contributing amino acids of amyloid Aβ_l-42_ and interacting residues of decoy peptides.

| **Peptide** | **Contributing residues of Aβ<sub>1-42</sub>** | **Contributing residues of peptide** |
|---|---|---|
| PAI-AD-400a | Phe 19<br>Lys 16 | Arg 1<br>Phe 4, Phe 5 |
| PAI-AD-400b | Phe 20 | Phe 5 |
| PAI-AD-400c | Lys 16<br>Glu 22<br>Asp 23 | Trp 4, Tyr 5<br>Arg 1, Leu 2<br>Arg 1 |
| PAI-AD-400d | Glu 22 | Arg 1 |
| PAI-AD-400e | Phe 20, Phe 19, Asp 23 | Trp 4 |
| PAI-AD-400f | Glu 22, Asp 23<br>His 13 | Arg 1<br>Pro 4 |
| PAI-AD-400g | Phe 19, Glu 22 | Arg 1 |
| PAI-AD-400h | Glu 22, Asp 23<br>Phe 20<br>Lys 16 | Trp 4<br>Trp 4<br>Trp 5 |
| PAI-AD-400i | Phe 19, Glu 22<br>Glu 22<br>Lys 16 | Lys 1<br>Leu 2<br>Trp 4 |
| PAI-AD-400j | Glu 22, Asp 23<br>Phe 19 | Lys 1<br>Trp 3 |
| PAI-AD-400-C | Lys 16<br>Glu 22 | Val 3<br>Lys 1 |

### Effect of engineered decoy peptide concentration on the aggregation of Aβ_1-42_ – Calculation of dissociation constants and therapeutic window for the peptides

The effect of peptide concentration was measured by analyzing the change in size of Aβ_1-42_ in the presence of different concentrations of decoy peptides. In the absence of any decoy peptide (0 µM), Aβ_1-42_ exhibited robust aggregation as represented by the 100% relative size reference baseline across all four experimental panels (**Figure 5c**). All four decoy peptides demonstrated a clear and statistically significant reduction in the relative size of Aβ_1-42_ aggregates at a concentration of 5 µM, confirming that each peptide possess intrinsic potential of dissociating Aβ_1-42_ aggregates (**Figure 5c**). The effect at 5 µM was consistent across all peptides tested, suggesting that this concentration represents a critical threshold at which peptide-amyloid interactions are most effective in suppressing aggregate growth. However, a notably relevant observation was made across all four peptides: the extent of Aβ_1-42_ aggregate dissociation exhibited a pattern wherein the maximum inhibitory effect was consistently observed at 5 µM, with a progressive partial loss of efficacy at higher concentrations of 10 µM and 20 µM.

PAI-AD-400a demonstrated the most pronounced activity across all concentrations tested. At 5 µM, PAI-AD-400a reduced the relative aggregate size of Aβ_1-42_ to approximately **∼**21% of the untreated control, corresponding to an inhibition efficiency of **∼**79% which is the highest observed in the entire peptide series tested. This dramatic reduction in Aβ_1-42_ aggregate size at the lowest tested concentration strongly suggests that PAI-AD-400a engages Aβ_1-42_ with high affinity and effectively suppresses the formation of large fibrillar aggregates. At 10 µM and 20 µM, relative aggregate size increased to approximately **∼**33% and ∼50% respectively, though these values remain substantially below the untreated control. The effects of different peptides at various concentrations is shown in **Figure 3**. At 5 µM, PAI-AD-400c, PAI-AD-400d and PAI-AD-400h reduced Aβ_1-42_ aggregate size by ∼67%, 61% and 60% respectively.

To quantitatively characterize the biphasic behavior of each peptide, the half-maximal inhibitory concentration (IC50) for disaggregation and half-maximal effective concentration (EC50) for re-aggregation were estimated by linear interpolation of normalized hydrodynamic size data using Eq. 1.

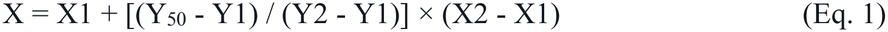

As shown in **Table VI**, all four engineered decoy peptides demonstrated identical IC50 values of 2.50 µM for disaggregation, suggesting a conserved inhibitory mechanism across the peptide series. EC50 values for re-aggregation showed greater variation, with PAI-AD-400h exhibiting the highest EC50 (11.84 µM), followed by PAI-AD-400a, PAI-AD-400c (11.20 µM each), and PAI-AD-400d (10.80 µM). These results demonstrate thatPAI-AD-400a exhibits the highest amyloid disaggregation potential of all peptides examined at a concentration of 5 µM.

**Table VI:** Disaggregation and reaggregation kinetics of engineered decoy peptides.

| **Peptides** | **Reduction (%) at 5 µM concentration** | **IC50 µM (disaggregation)** | **EC50 µM (reaggregation)** |
|---|---|---|---|
| PAI-AD-400a | 78.90 | 2.50 | 11.20 |
| PAI-AD-400c | 60.78 | 2.50 | 11.20 |
| PAI-AD-400d | 66.92 | 2.50 | 10.80 |
| PAI-AD-400h | 59.97 | 2.50 | 11.84 |

### Length of incubation with decoy peptides on Aβ_1-42_ aggregates

The dissociation efficiency of the peptide PAI-AD-400a on Aβ_1-42_ aggregates was evaluated by monitoring the relative size change of aggregates over a 24-hour incubation period using dynamic light scattering (DLS). As shown in **Figure 5d**, the size of the Aβ_1-42_ aggregate at each time point is considered as 100% and the size of the unaggregated Aβ_1-42_ after incubation with the peptide (Aβ_1-42_ + PAI-AD-400a) was calculated. Results show that the Aβ_1-42_ aggregate incubated in the presence of the peptide demonstrated a time-dependent reduction in relative size. In the initial 4 h after incubation, no significant change in the size was observed. However, a pronounced decrease in Aβ_1-42_ aggregate size was seen at 6h (∼66%), which became markedly significant by 24h, where the relative aggregate size was reduced by 61% of the control value. This progressive, time-dependent reduction in aggregate size strongly suggests that the peptide interferes with Aβ_1-42_ aggregation kinetics, likely by destabilizing pre-formed oligomeric intermediates, capping fibril ends to prevent further elongation or promoting the disassembly of existing aggregates. Collectively, these findings support that the PAI-AD-400a peptide is a potent modulator of Aβ_1-42_ aggregation, achieving a significant reduction in aggregate size at 24 h compared to the untreated controls. This highlights the therapeutic potential of the PAI-AD-400a peptide for disassembly of Aβ_1-42_ aggregates.

### Effect of engineered decoy peptides on amyloid-treated human neurons

The therapeutic potential of the decoy peptides was evaluated in human brain neurons by monitoring changes in the release of the FDA biomarker pTau217 (**Figure 6**). Results from the study demonstrates that the treatment of AD neurons with PAI-AD-100d and PAI-AD-100e, significantly reduce pTau217 release from amyloid-treated human neurons in culture.

**Figure 6:**
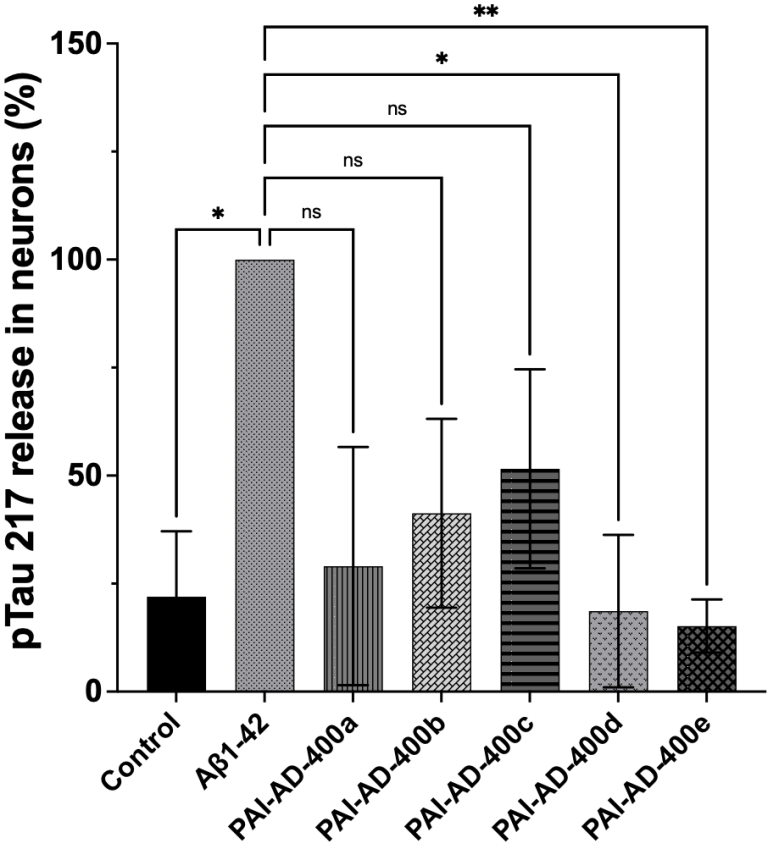
AI engineered decoy peptides PAI-AD-400d and PAIO-AD-400e bind to beta amyloid A _1-42_, and significantly lower the FDA approved biomarker pTau217 release from human AD neuron phenotype (SH-SY5Y + A _1-42_). The concentration of pTau217 in A _1-42_ treated human neuronal SH-SY5Y cells was taken as 100%. Control represents SH-SY5Y cells with no treatment. Statistical analysis was performed using one-way ANOVA and Dunnett’s test. ns: non-significant data and significance as *p<0.05 and **p<0.001.

### Effect of engineered decoy peptides on amyloid-treated human brain organoids

The therapeutic potential of the decoy peptides was further evaluated in human brain organoids by monitoring changes in the size of human brain organoids (data not shown). The results indicated that the treatment with PAI-AD-100a, PAI-AD-100b, and PAI-AD-100e resulted in a significant increase in organoid size compared with both the untreated control and amyloid-treated organoids. Notably, all decoy peptide-treated organoids exhibited an increase in size relative to the control, suggesting a potential reversal of the symptoms in the amyloid infected tissue.

## DISCUSSION

This study lays the groundwork for the use of structural biology and AI in porosome-targeted, accelerated screening, designing and development of precision, safe and effective medicines. The identified small molecules and engineered decoy peptides that dissociate the beta amyloid complexes and reduce the release of the FDA designated biomarker for Alzheimer’s pTau217^12^ in AD neurons, is a testament of the power and scope of this drug development approach. These new drugs are being further tested using human brain organoids and in animal models of the disease. These and other similar results including the atomic details of the current study is being resolved using cryo-EM and implemented to train AI agents for porosome-targeted drug design and development. In addition to these new and novel small molecules and peptide therapies, the porosome reconstitution biologic therapy that received Orphan Drug Designation by the FDA for cystic fibrosis, and has additionally demonstrated pTau217 reduction and the reversal of Alzheimer’s in human brain organoid system, is being fast tracked. These therapies are a shift from conventional approaches focused primarily on amyloid clearance and inflammation. As previously reported^4,5^, despite diverse mechanisms of action, most therapeutic strategies have centered on amyloid clearance, neurotransmitter modulation, or inflammation control. In contrast, the current study takes an AI and systems-level approach to correcting AD at every stage of the disease.

## Contributions

Porosome-targeted drug design and discovery was developed at Porosome Therapeutics, Inc. The research design and part of manuscript writing was performed by Bhanu P. Jena (B.P.J). The performance of the study and writing of the report was carried out by Simran Bhatia (SB) and in-part conducted by Won Jin Cho (W-J.C). Sushmita R. Patil (S.R.P) helped in some wet lab studies. All authors participated in the critical reading and discussion of the manuscript.

## Acknowledgments

The work presented in this article was supported by Porosome Therapeutics, Inc., and the Viron Molecular Medicine Institute, Boston, MA. Work presented in this article is patent protected by Porosome Therapeutics, Inc., Boston, MA.

## REFERENCES

1. Madeira C, et al. Elevated glutamate and glutamine levels in the cerebrospinal fluid of patients with probable Alzheimer’s disease and depression. Front Psychiatry. 2018;9:561.

2. Peña-Bautista C, et al. Plasma alterations in cholinergic and serotonergic systems in early Alzheimer disease: diagnostic utility. Clin Chim Acta. 2020;500:233–240.

3. Snowden SG, et al. Neurotransmitter imbalance in the brain and Alzheimer’s disease pathology. J Alzheimers Dis. 2019;72(1):35–43.

4. Cho WJ, et al. Reprogramming the neuronal secretory and metabolic machinery using correctors for Alzheimer’s therapy. bioRxiv. 2024 Nov 9; doi:10.1101/2024.11.09.622805.

5. Shang Y, et al. Mechanism of clinically relevant neurosecretory and metabolic impairment in Alzheimer’s and identification of engineered nanotherapy. bioRxiv. 2025 Apr 9; doi:10.1101/2025.04.09.647859.

6. Jena BP. Cellular Nanomachines: Nature’s Engineered Marvels. Cham: Springer Nature; 2020. p.1–109. ISBN: 9783030444952.

7. Jena BP. Secretion machinery at the cell plasma membrane. Curr Opin Struct Biol. 2007;17(4):437–443. doi:10.1016/j.sbi.2007.07.002.

8. Schekman R. The secrets of secretion: protein transport in cells. Front Young Minds. 2023;11:1063926. doi:10.3389/frym.2023.1063926.

9. Lee JS, Jeremic A, Shin L, Cho WJ, Chen X, Jena BP. J Proteomics. 2012;75(13):3952–3962. doi:10.1016/j.jprot.2012.05.017.

10. Honorato, R.V., et al., The HADDOCK2. 4 web server for integrative modeling of biomolecular complexes. Nat. Protoc, 2024. 19(11): p. 3219–41.

11. Xue, L.C., et al., PRODIGY: a web server for predicting the binding affinity of protein–protein complexes. Bioinformatics, 2016. 32(23): p. 3676–8.

12. Gaffarova S.S. Blood biomarker in Alzheimer’s disease: pTau217 and its implementation in clinical practice. J Advances Drug Res. 2026.17(5).

